# Mitochondrial Dysfunction and Genotoxic Stress Model Transcriptomic Signatures of Alzheimer’s Disease in Neurons

**DOI:** 10.64898/2026.12.08.772085

**Authors:** Duncan Croll, Fiona Senchyna, Kevin Schneider, Anja Sandholm, Rachel Butterfield, Ian S. Brown, Tyler A. U. Hilsabeck, Sally K. Mak, Kenneth A. Wilson, Hayk Davtyan, Mathew Blurton-Jones, Joseph R. Herdy, Fred H. Gage, David Furman, Lisa M. Ellerby, Jun-Wei B. Hughes, Pierre-Yves Desprez

## Abstract

The etiology of sporadic Alzheimer’s disease (AD) has yet to be elucidated. Recently, neuronal senescence has emerged as a possible contributor. Some reports describe elevated levels of senescent-like neurons in post-mortem human AD brains relative to age-matched healthy controls. However, it remains unclear what stressors underlie this senescent-like phenotype in sporadic AD. Here, we evaluate the effects of two age-related stressors, genotoxic stress and mitochondrial stress, on healthy patient-derived induced neurons (iNs). We show that genotoxic stress induces a p21-associated neuronal senescent-like phenotype, whereas mitochondrial stress produces only select features of senescence without engaging the canonical p16/pRB or p53/p21 pathways. Neither stressor induced a broad senescence-associated secretory phenotype (SASP) in iNs. Furthermore, we demonstrate that both stressors reproduce changes in gene expression observed in iNs derived from AD patients, with mitochondrial stress producing a stronger overlap in gene expression signatures. Our findings emphasize the importance of mitochondrial dysfunction, and to a lesser extent genotoxic stress, as potential drivers of neuronal dysfunction in sporadic AD.

## INTRODUCTION

Alzheimer’s disease (AD) is the most common cause of dementia [1]. A minority of AD cases (≤1%) are autosomal dominant, caused by mutations in the APP, PSEN1, or PSEN2 genes [1]. The remaining late-onset, “sporadic” cases nonetheless have a substantial genetic component: the APOE ε4 allele is the strongest genetic risk factor, with homozygosity conferring very high lifetime risk [2–5], and dozens of additional risk loci have been identified [6]. Still, the causes of sporadic AD remain incompletely understood.

Sporadic AD is strongly linked to aging [7]. The brain is particularly susceptible to age-related damage in part because neurons are long-lived, post-mitotic cells [8]. Following neurodevelopment, the same neurons must persist and maintain function throughout an individual’s lifespan, continuously facing stress and accumulating damage over time [9].

Cellular senescence is a stress-induced cell state change characterized by cell cycle arrest, resistance to apoptosis, and a senescence-associated secretory phenotype (SASP) comprising cytokines, proteases, growth factors, and extracellular matrix components [10]. Senescent cells have been shown to accumulate with age in multiple tissues in humans [11] and to drive age-related pathologies in mice [12]. Though originally defined in replicating cell types, the concept has been extended to post-mitotic cells, notably neurons [13–16].

Senescence-associated cell cycle regulators p16-INK4A (p16) and p19-INK4D (p19) have been shown to be elevated in the prefrontal cortices of patients with AD compared to cognitively normal controls, indicating neuronal senescence may play a role in AD [16, 17]. The precise mechanisms driving the increase in senescent-like neurons in human AD brains remain unknown.

Several stressors shown to induce cellular senescence are also hallmarks of AD. Two candidates of particular interest are genotoxic stress and mitochondrial dysfunction. DNA damage has been shown to induce a p21-dependent senescent-like phenotype in mature post-mitotic neurons in mice [15]. Additionally, post-mortem human AD brains exhibit increased levels of DNA double-strand breaks (DSBs) compared to non-AD brains in the hippocampus and the frontal cortex [18–20]. Similarly, mitochondrial dysfunction has been shown to promote senescence [21–23], and mitochondrial defects have been widely observed in human AD brains, with impaired oxidative phosphorylation among the most commonly reported [24–29].

Here, we use patient-derived directly-induced neurons (iNs) to characterize senescent-like phenotypes induced by genotoxic stress or mitochondrial dysfunction in neurons and to determine whether cell states associated with these stressors are relevant to AD. iNs, which are generated by directly differentiating fibroblasts into neurons without passing through a pluripotent stage, provide a useful *in vitro* model for studying human neuronal aging processes [30, 31]. In bypassing the pluripotent stage, iNs maintain age-related characteristics of the donor fibroblasts from which they were derived [32].

We show that genotoxic stress produces a p21-associated senescent-like phenotype in iNs, while mitochondrial dysfunction produces only select features of senescence, without engaging the p53/p21 and p16/pRB pathways. Using bulk RNA-sequencing (bulk RNA-seq), we show that both stressors recapitulate changes in gene expression observed in iNs from AD donors, with mitochondrial dysfunction producing a stronger overlap with this AD-associated transcriptomic signature. These findings reinforce genotoxic stress as a driver of post-mitotic senescence and highlight mitochondrial dysfunction as a strong contributor to AD-associated transcriptomic changes in human neurons.

## METHODS

### Primary Dermal Fibroblasts

The primary human dermal fibroblasts used in this study were purchased from Lifeline Cell Technology (FC-0024), ATCC (PCS-201-012), and Lonza Bioscience (CC-2511), or provided by the University of California Irvine Alzheimer’s Disease Research Center (UCI ADRC) within the UC Irvine Institute for Memory Impairments and Neurological Disorders (UCI MIND). Fibroblasts from the UCI ADRC were collected via skin punch biopsy from a participant who provided written informed consent under a protocol approved by the UCI Institutional Review Board. Donor information is provided in Supplementary Table 1.

### Induced Neurons (iNs)

Patient-derived dermal fibroblasts were reprogrammed into induced neurons using a lentiviral vector encoding transcription factors NGN2 and ASCL1, pLVX-UbC-rtTA-Ngn2:2A:Ascl1 (Addgene, 127289). Two days before transduction, fibroblasts were seeded in growth medium at a density of 0.3 million cells per well in a 6-well plate. On the day of transduction, a transduction mix was prepared by adding lentivirus to growth medium containing 4 µg/mL of polybrene. Polybrene and virus were thawed on ice prior to use. Lentivirus volume was calculated to achieve an MOI of 20, assuming approximately 0.6 million cells per well at the time of transduction. Next, the growth medium in the 6-well plate containing the patient-derived fibroblasts was replaced with the transduction mix. After 24 hours, the transduction mix was replaced with growth medium, and the cells were left undisturbed for 72 hours. Cells were then passaged and seeded in growth medium containing 1 µg/mL of puromycin for a puromycin selection period of at least 2 weeks.

For conversion of fibroblasts to neurons, transduced fibroblasts were seeded in growth medium with puromycin at a density of 0.5 million cells per well in 12-well plates or 0.08 million cells per well in 96-well plates. The following day, growth medium was replaced with conversion medium. Cells were then cultured in conversion medium for a period of 21 days.

### Drug Treatments

iNs treated with doxorubicin were cultured in mature neuronal medium with 250 nM doxorubicin (Millipore Sigma, D1515) for 24 hours, followed by 13 days in mature neuronal medium without drug. iNs treated with antimycin A were cultured in mature neuronal medium with 500 nM antimycin A (Millipore Sigma, A8674) for 14 days. Doxorubicin was dissolved in water, and antimycin A was dissolved in DMSO. Antimycin A and DMSO comprised 0.025% of the 500 nM antimycin A mature neuronal medium volume. iNs cultured in drug-free or 0.025% DMSO mature neuronal media were used as controls.

### Bulk RNA Sequencing

Cells were lysed and RNA was isolated from the cell lysate using instructions from the ISOLATE II RNA Mini Kit (Meridian Bioscience, BIO-52073) with a minor modification: 350 µL Lysis Buffer RLY and 3.5 µL B-ME was added to each well of a 12-well plate, and then cells were harvested using cell scrapers prior to collection. RNA in RNase-free water was sent to Novogene for sequencing. Novogene conducted RNA sample quality control, mRNA library preparation (poly A enrichment), sequencing using an Illumina NovaSeq X Plus Series (PE150, 20 million reads per sample), and data quality control. Raw sequencing data were provided by Novogene as FASTQ files.

### Bulk RNA-Seq Data Processing

Raw reads were aligned locally using HISAT2 (version 2.2.1) in Linux, performing alignment against a standard reference transcriptome for Homo sapiens (GRCh38 genome). Read counts per sample were then summarized in gene-level count matrix form using featureCounts (version 2.0.6). Principal component analysis (PCA) was performed on variance-stabilized counts using the prcomp function. PCA plots before batch correction, after batch correction, and after batch correction with drug treatment annotations are included in Supplemental Figures 1A, 1B, and 1C, respectively. Batch correction was applied to variance-stabilized counts using the removeBatchEffect function from the limma package in R.

### Differential Expression Analysis

Differential expression analysis was performed using the DESeq2 package in R. The design used was: ∼ Batch + Sex + Age + Condition. Prior to differential expression analysis, low-count genes were filtered out, such that only genes with a count of at least 10 in a minimum of 6 of the 18 samples were kept. Untreated (UT) iNs were used as the control in contrasts for both Doxo- and AMA-treated iNs.

### Volcano Plots

Volcano plots were generated using the EnhancedVolcano package in R.

### Enrichment Analyses

Gene Ontology enrichment analyses were performed using the enrichGO function from the clusterProfiler package in R. p-value cutoff parameter was 0.05 and q-value cutoff parameter was 0.05. Benjamini-Hochberg was applied to compute adjusted p-values.

### Rank-Rank Hypergeometric Overlap

Rank-Rank Hypergeometric Overlap (RRHO) plots were generated using the RRHO2 package in R.

### AD iN Gene Expression Data

AD iN gene expression data for RRHO comparisons with doxorubicin-treated and antimycin A-treated iN gene expression data were obtained from Mertens et al. [33].

### Immunocytochemistry

Immunostaining was performed as previously described in Hughes et al. [34], using the following primary antibodies: p16 (Abcam, ab270058, 1:50), p21 (Abcam, ab109520, 1:100), LMNB1 (Abcam, ab229025, 1:1000), and MAP2 (Novus Biologicals, NB300-213, 1:400), and the following secondary antibodies: Alexa Fluor 488 Goat anti-Chicken (Invitrogen, A32931, 1:400), Alexa Fluor 555 Goat anti-Mouse (Invitrogen, A32727, 1:400), and Alexa Fluor 647 Goat anti-Rabbit (Invitrogen, A32733, 1:400).

### Image Acquisition and Analysis

Images were acquired and analyzed using the pipeline described in Hughes et al. [34].

### Hallmarks of Aging Enrichment Analyses

Hallmarks of Aging Enrichment analysis was performed using the framework described in Fuentealba et al. [35].

### Conditioned Media

Conditioned media from drug-treated iNs were collected 14 days after treatment initiation, 48 hours after the last media change. Samples were placed on ice and then centrifuged at 10,000 x g for 15 minutes at 4 °C to pellet debris. Supernatant was stored at −80 °C.

### Cytokine Array

Cytokine levels in conditioned media (CM) from iNs were measured using the Proteome Profiler Human XL Cytokine Array Kit (Bio-Techne / R&D Systems, Catalog No. ARY022B) according to the manufacturer’s instructions with one modification: 1x Array Buffer 4/6 was substituted for Array Buffer 6 on day 1. 500 µL of CM was used for each array. Blots were imaged and pixel intensities were quantified using Bio-Rad Image Lab Software 6.1. Heatmaps were generated in GraphPad Prism.

### Weighted Gene Co-Expression Network Analysis

Weighted gene co-expression network analysis (WGCNA) was performed as described in Hughes et al. [34]. The gene expression matrix used for WGCNA was the variance-stabilized count matrix extracted from the same DESeq2 object used for differential expression analysis. Additionally, a batch correction was applied to the variance stabilized gene count matrix using removeBatchEffect from the limma package in R.

### Statistical Analysis

Statistical analyses of immunocytochemistry staining quantification data in Figure 3 were performed using GraphPad Prism. The same 3 donors were used across all treatment groups. For p16, p21, and Lamin B1, 3 wells were used per donor. For nuclear area, 12 wells were used per donor. Untreated and treated groups were compared by Wilcoxon matched-pairs signed rank test. In the graphs presented, individual points represent wells, bars represent the mean, and error bars represent ± SD. Significance was defined as follows: *p < 0.05; **p < 0.01; ***p < 0.001; ns = non-significant.

iNs used for bulk RNA-seq were derived from 6 donors, with 2 batches of 3 donors. For all analyses, all 6 donors were included. Differential expression analysis was conducted using DESeq2 in R with a design of ∼ Batch + Sex + Age + Condition.

GO enrichment analyses were performed using enrichGO from the clusterProfiler package in R, with a q-value cutoff of 0.05 and Benjamini-Hochberg to compute adjusted p-values throughout. In Fig. 1, this analysis was performed using genes with adjusted p-values < 0.05.

**Fig. 1.**
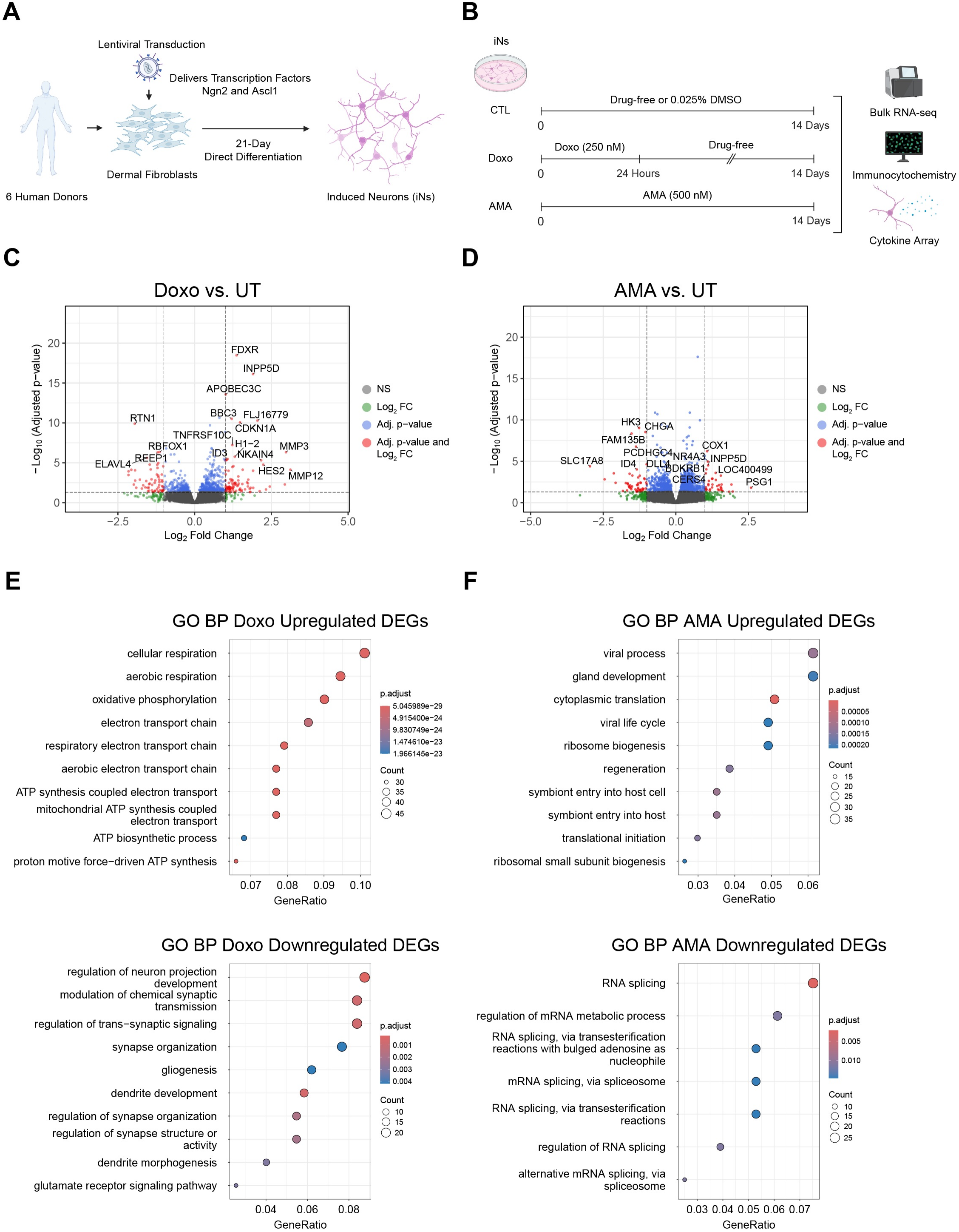
Doxorubicin and antimycin A treatment elicit distinct transcriptomic responses in iNs (A) Direct reprogramming of patient-derived dermal fibroblasts using a lentiviral vector encoding transcription factors NGN2 and ASCL1 over a 21-day period. (B) Doxorubicin (Doxo) and antimycin A (AMA) treatment regimens with 14-day timepoint for bulk RNA-sequencing (bulk RNA-seq), immunocytochemistry, and secretory profiling via cytokine array. (C,D) Volcano plots displaying differentially expressed genes (DEGs) between drug-treated induced neurons (iNs) and untreated controls (UT) for Doxo (C) and AMA (D). Log_2_ fold change cut-off lines at ±1 and -log_10_ (adjusted p-value) cut-off line at -log_10_(0.05). (E) Gene Ontology (GO) enrichment analysis using biological processes on statistically significant (adjusted p-value < 0.05) up- and downregulated DEGs in Doxo-treated iNs relative to UT iNs. (F) GO enrichment analysis using biological processes on statistically significant (adjusted p-value < 0.05) up- and downregulated DEGs in AMA-treated iNs relative to UT iNs

Overlaps between treated iN and AD signatures in Figure 2 and Supplemental Figure 2 were assessed using RRHO, which tests the significance of overlaps between various subsets of two ranked gene lists using the hypergeometric test. GO enrichment analysis was then performed using genes co-upregulated and co-downregulated in treated iNs and AD iNs using the subsets from each ranked gene list yielding the most significant overlap as identified by the hypergeometric test from RRHO analysis.

**Fig. 2.**
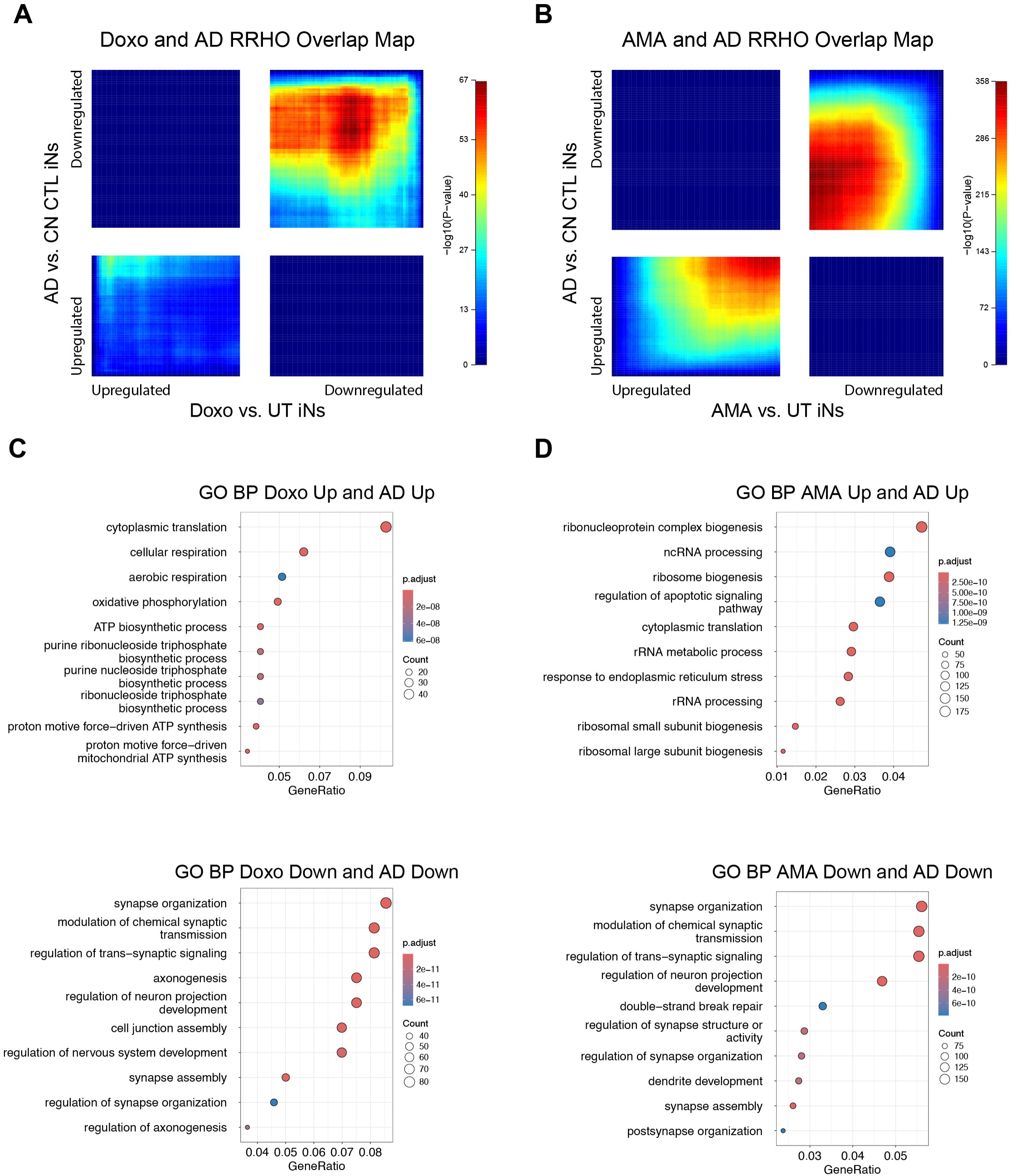
Doxorubicin- and antimycin A-treated iNs exhibit transcriptomic signatures of AD (A) Rank-rank hypergeometric overlap (RRHO) map comparing Doxo-treated iNs versus UT iNs and Alzheimer’s disease (AD) versus cognitively normal control (CN CTL) iNs. (B) RRHO map comparing AMA-treated iNs versus UT iNs and AD versus CN CTL iNs. (C) GO enrichment analysis using biological processes on genes upregulated (top) or downregulated (bottom) in both Doxo-treated iNs and AD iNs with the most significant overlaps as identified by RRHO. (D) GO enrichment analysis using biological processes on genes upregulated (top) or downregulated (bottom) in both AMA-treated iNs and AD iNs with the most significant overlaps as identified by RRHO. The AD versus CN CTL iN gene expression data were obtained from Mertens et al. [33]

**Fig. 3.**
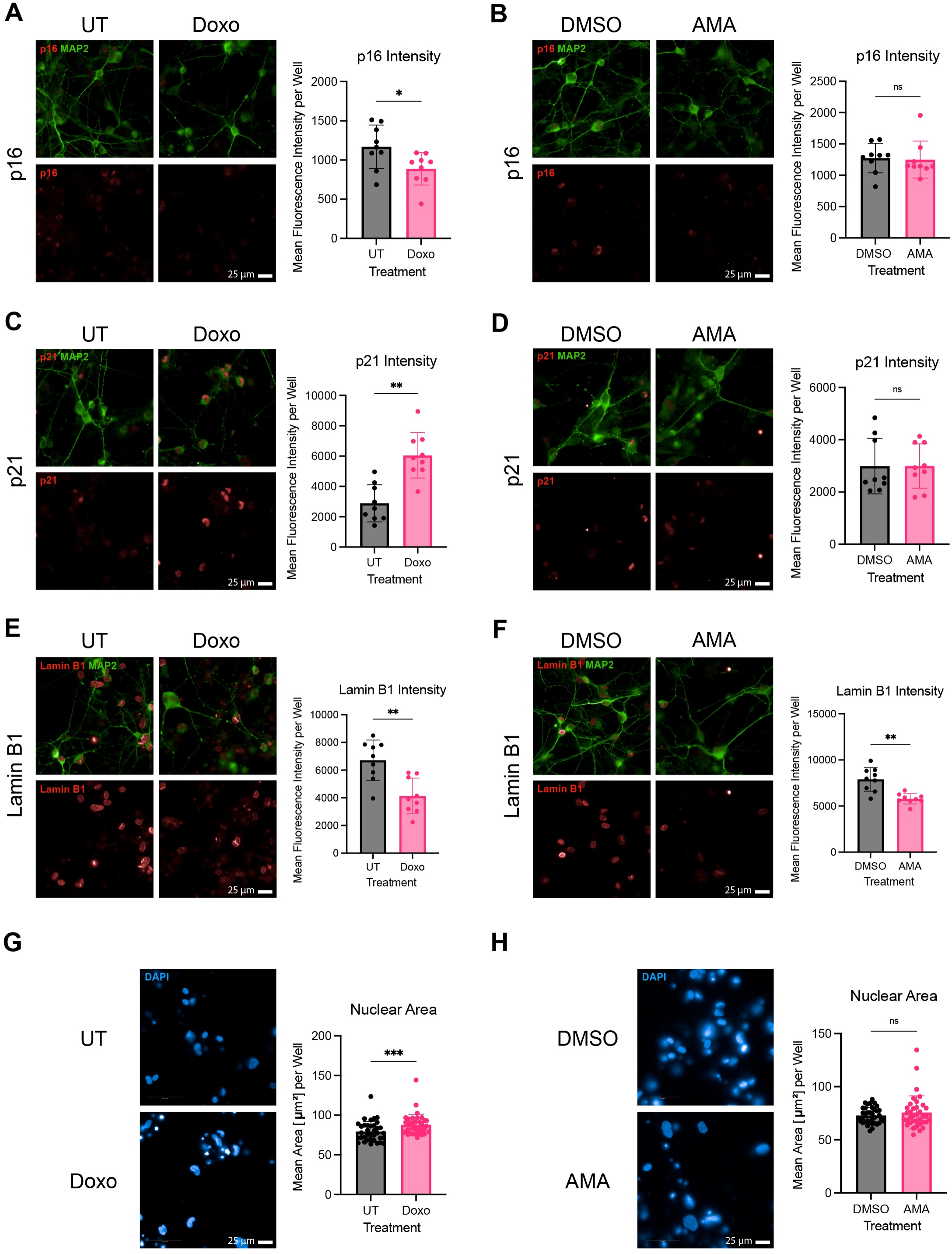
Doxorubicin triggers a p21-associated senescent-like phenotype in iNs while antimycin A induces Lamin B1 loss only (A) Representative images of immunocytochemistry staining for p16 (red) and MAP2 (green) (left) and quantification of mean p16 nuclear fluorescence intensity (right) in UT and Doxo-treated iNs. (B) Representative images of immunocytochemistry staining for p16 (red) and MAP2 (green) (left) and quantification of mean p16 nuclear fluorescence intensity (right) in DMSO control and AMA-treated iNs. (C) Representative images of immunocytochemistry staining for p21 (red) and MAP2 (green) (left) and quantification of mean p21 nuclear fluorescence intensity (right) in UT and Doxo-treated iNs. (D) Representative images of immunocytochemistry staining for p21 (red) and MAP2 (green) (left) and quantification of mean p21 nuclear fluorescence intensity (right) in DMSO control and AMA-treated iNs. (E) Representative images of immunocytochemistry staining for Lamin B1 (red) and MAP2 (green) (left) and quantification of mean Lamin B1 nuclear fluorescence intensity (right) in UT and Doxo-treated iNs. (F) Representative images of immunocytochemistry staining for Lamin B1 (red) and MAP2 (green) (left) and quantification of mean Lamin B1 nuclear fluorescence intensity (right) in DMSO control and AMA-treated iNs. (G) Representative images (left) and quantification (right) of nuclear area determined using DAPI (blue) staining in UT and Doxo-treated iNs. (H) Representative images (left) and quantification (right) of nuclear area determined using DAPI (blue) staining in DMSO control and AMA-treated iNs. The scale bar in all images indicates 25 µm. Statistical significance was assessed by Wilcoxon matched-pairs signed rank test; *p < 0.05; **p < 0.01; ***p < 0.001; ns = non-significant

Hallmarks of aging enrichment analysis in Figure 4 was conducted using genes with |log2FoldChange| > 0.5 and padj < 0.01 as determined by DESeq2. In Supplemental Figure 3, hallmarks of aging enrichment analysis was conducted using genes with log2FoldChange > 0.5 or log2FoldChange < −0.5 with padj < 0.01 as calculated by DESeq2.

**Fig. 4.**
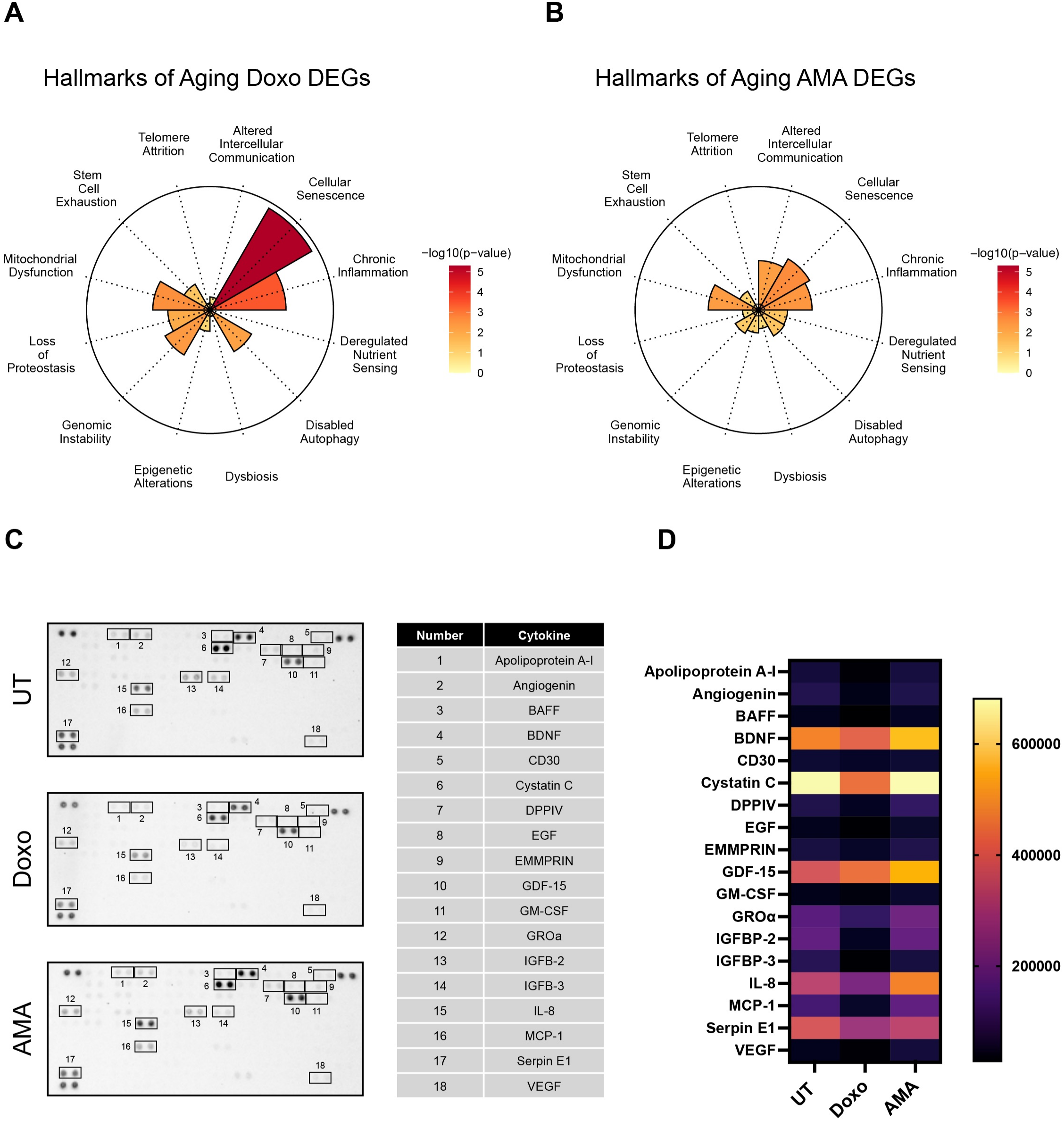
Cellular senescence is the most enriched hallmark of aging at the transcriptomic level in both groups of drug-treated iNs (A,B) Enrichment analysis using curated hallmarks of aging gene sets on DEGs with | log_2_ fold change | > 0.5 and adjusted p-value < 0.01 from Doxo-treated iNs (A) and AMA-treated iNs (B). p-values from enrichment analysis were determined using Fisher’s exact test. The hallmarks of aging gene sets used for enrichment analysis were obtained from Fuentealba et al. [35]. (C) Images of cytokine array membranes incubated with conditioned medium from UT iNs (top), Doxo-treated iNs (middle), and AMA-treated iNs (bottom). Numbered boxes and the corresponding reference table indicate cytokines for which pixel intensity was greater than 50,000 in at least one of the three conditions. (D) Heatmap displaying pixel intensities for the 18 cytokines from (C) exceeding the 50,000-pixel intensity threshold in at least one condition. One cytokine array membrane was used per condition

Gene Set Enrichment Analysis (GSEA) in Supplemental Figure 3A was performed using fgsea, with genes ranked according to the Wald statistic and padj < 0.05 as the significance threshold.

Following Weighted Gene Co-Expression Network Analysis, correlations between module eigengenes and treatment conditions were assessed using Pearson correlation coefficients, with p-values reported in Figure 5.

**Fig. 5.**
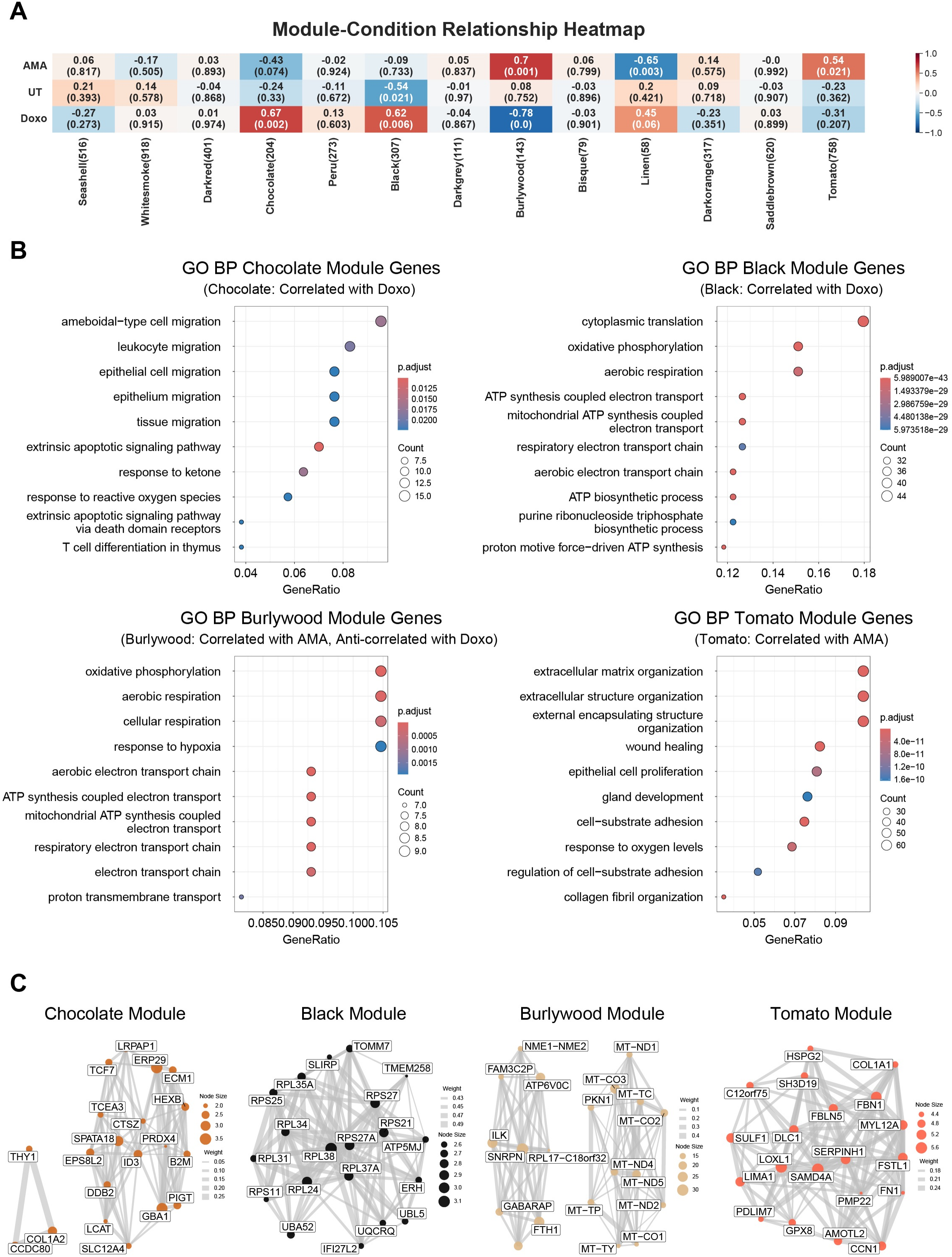
Weighted gene co-expression network analysis identifies transcriptomic programs associated with doxorubicin and antimycin A treatment in iNs (A) Module-trait relationships heatmap displaying Pearson correlation coefficients between module eigengenes and treatment conditions. p-values indicated in parentheses. (B) GO enrichment analysis using biological processes on genes from modules reaching significance in any of the three treatment conditions. (C) Networks of the 20 most highly connected genes in modules reaching significance in any of the treatment conditions

### Code Availability

All analysis code and figure-generation notebooks used in this study will be deposited on GitHub and made publicly accessible at the time of manuscript publication.

### AI Use Disclosure Statement

ChatGPT and Claude were used to assist with code development and debugging.

## RESULTS

### Doxorubicin and antimycin A treatment elicit distinct transcriptomic responses in iNs

We generated iNs by directly reprogramming dermal fibroblasts from 6 human donors (Supplementary Table 1) using an inducible lentiviral vector encoding the transcription factors NGN2 and ASCL1 over a 21-day period (Figure 1A). To induce genotoxic and mitochondrial stress in iNs, we treated iNs from each donor with doxorubicin (Doxo), a chemotherapeutic agent known to induce DNA double-strand breaks [36], or antimycin A (AMA), which inhibits complex III of the electron transport chain, disrupting oxidative phosphorylation [37]. Doxo treatment was performed for 24 hours, whereas AMA treatment was performed for a full 14 days. Control iNs were cultured in either drug-free media or DMSO as a vehicle control. Bulk RNA-seq and protein-level analyses were performed on Doxo-treated, AMA-treated, and control iNs at the 14-day mark (Figure 1B).

Principal component analysis (PCA) revealed that samples clustered primarily by donor (Supplemental Figure 1C). Within each donor cluster, Doxo-treated samples separated from control samples along the PC2 axis, while AMA-treated samples separated from control samples along the PC1 axis, suggesting shared transcriptomic responses to each treatment across donors (Supplemental Figure 1C). Differential expression analysis identified numerous significant differentially expressed genes (DEGs) associated with each treatment (Supplementary Table 2,3), with Doxo-treated iNs showing upregulation of p53 transcriptional targets CDKN1A, FDXR, and BBC3, characteristic of a DNA damage response (Figure 1C,D). Gene Ontology (GO) enrichment analysis showed that the upregulated DEGs in the Doxo-treated iNs were enriched for biological processes relating to cellular respiration, the electron transport chain, and ATP synthesis (Figure 1E; Supplementary Table 4). Downregulated DEGs in the Doxo-treated iNs were enriched for terms relating to regulation of synaptic development, signaling, and organization (Figure 1E; Supplementary Table 5). Surprisingly, the DEGs in the AMA-treated iNs showed no enrichment for mitochondria-related terms; rather, upregulated DEGs were enriched for cytoplasmic translation, ribosome biogenesis, and viral response processes, and downregulated DEGs were enriched for RNA splicing (Figure 1F; Supplementary Table 6,7). Thus, both treatments resulted in distinct transcriptomic signatures, with the downregulation in synapse-associated terms in Doxo-treated iNs potentially suggesting relevance to AD.

### Doxorubicin- and antimycin A-treated iNs exhibit transcriptomic signatures of AD

To determine whether the transcriptomic changes induced by Doxo or AMA treatment are relevant to AD, we compared them to transcriptomic changes observed in iNs derived from AD donors relative to cognitively normal controls (CN CTL) from Mertens et al. [33]. We did this using Rank-Rank Hypergeometric Overlap (RRHO), which evaluates the statistical significance of overlaps between two ranked gene lists and then produces a heatmap indicating concordance or discordance between the two sets [38, 39]. RRHO is advantageous in that it compares full gene lists ranked using differential expression analysis results, without using log2FC or adjusted p-value cutoffs, capturing overlaps in gene sets that may be missed by Venn diagram-based overlap analysis. RRHO analysis revealed that gene expression changes induced by Doxo and AMA in iNs were both concordant with those associated with AD (Figure 2A,B). The concordance between Doxo and AD signatures was strongest among downregulated genes from both groups, with modest overlap among upregulated genes from both groups (Figure 2A). The concordance between AMA and AD signatures was strong among both up- and downregulated genes from each group (Figure 2B). Additionally, correlation analysis of DESeq2 Wald statistics between each treatment signature and the AD iN signature revealed a higher correlation for AMA (Spearman ρ = 0.43) than for Doxo (ρ = 0.15).

Next, we performed GO enrichment analysis on the genes co-upregulated and co-downregulated in treated iNs and AD iNs with maximal overlap significance identified by RRHO. Genes co-upregulated in Doxo-treated and AD iNs were enriched in terms relating to cytoplasmic translation, cellular respiration, and ATP synthesis (Figure 2C; Supplementary Table 8). Genes co-upregulated in AMA-treated and AD iNs were enriched in terms relating to ribosome biogenesis, RNA processing, and response to ER stress (Figure 2D; Supplementary Table 9). For both drug treatments, genes co-downregulated in treated and AD iNs were enriched in terms relating to synaptic function and neuron projection development (Figure 2C,D; Supplementary Table 10,11). Interestingly, genes co-downregulated in AMA-treated and AD iNs also showed enrichment for double-strand break repair (Figure 2D).

To determine whether transcriptomic signatures from each treatment were also concordant with neuronal transcriptomic signatures from AD brains, we compared them to two AD neuronal signatures derived from snRNA-seq datasets in Grubman et al. [40] and Mathys et al. [41], again using RRHO, revealing that both treatment signatures showed concordance with the AD signatures from both snRNA-seq datasets (Supplemental Figure 2). Both the Doxo and the AMA signatures showed strongest concordance with the Grubman et al. [40] signature among co-upregulated genes, with only modest overlap among co-downregulated genes (Supplemental Figure 2A,B). Concordance between the Mathys et al. [41] signature and each treatment signature was instead observed primarily among co-downregulated genes (Supplemental Figure 2C,D), with slight overlap among co-upregulated genes with the AMA signature (Supplemental Figure 2D).

Taken together, these results indicate that gene expression changes induced by Doxo treatment and AMA treatment are both concordant with those observed in AD iNs and AD neurons, with AMA treatment producing stronger concordance with the AD iN signature.

### Doxorubicin triggers a p21-associated senescent-like phenotype in iNs while antimycin A induces Lamin B1 loss only

To characterize senescence programs in the Doxo- or AMA-treated iNs, we performed immunofluorescence staining to compare p16, p21, and Lamin B1 at the protein level in Doxo-treated iNs versus UT iNs and in AMA-treated iNs versus DMSO control iNs. Interestingly, Doxo treatment resulted in significantly decreased nuclear p16 intensity (Figure 3A). By contrast, AMA produced no significant changes in nuclear p16 intensity (Figure 3B). Doxo elicited significantly elevated nuclear p21 intensity (Figure 3C), while AMA produced no significant changes in p21 intensity (Figure 3D). Both treatments resulted in a significant loss of nuclear Lamin B1 intensity (Figure 3E,F). Doxo-treated iNs showed significant increases in nuclear area relative to UT, whereas AMA-treated iNs did not (Figure 3G-H). These results suggest that Doxo treatment triggers a p21-associated senescent-like phenotype in iNs, while AMA treatment activates select features of senescence without engaging the canonical p53/p21 or p16/pRB pathways.

### Cellular senescence is the most enriched hallmark of aging at the transcriptomic level in both groups of drug-treated iNs

For a more global view of what age-related processes neuronal responses to each treatment were most associated with, we performed enrichment analysis on differentially expressed genes (DEGs) from the Doxo- (Figure 4A) or AMA-treated (Figure 4B) iNs using 12 curated gene sets representing different hallmarks of aging [35]. DEGs from Doxo-treated iNs were enriched for genomic instability, consistent with a p53/p21-associated DNA damage response, as well as mitochondrial dysfunction (Figure 4A). Mitochondrial dysfunction was also significantly enriched among DEGs from the AMA-treated iNs (Figure 4B). Notably, cellular senescence was the most significantly enriched hallmark in both data sets (Figure 4A,B). Chronic inflammation was the next most enriched in both data sets, possibly suggesting secretory profiles in both groups of treated iNs (Figure 4A,B). Enrichment analysis performed separately on the up- and downregulated DEGs from each treatment group revealed that these hallmarks were enriched among upregulated DEGs, with no significant hallmark enrichment observed among downregulated DEGs (Supplemental Figure 3B,C).

To characterize the senescence-associated secretory phenotypes (SASP) resulting from each treatment, we used a cytokine array to survey the levels of 105 cytokines present in conditioned media (CM) from Doxo- or AMA-treated iNs (Figure 4C; Supplemental Figure 4A). Surprisingly, the majority of cytokines measured showed low signal intensity across all three conditions (Supplemental Figure 4A). Eighteen cytokines exceeded a signal intensity of 50,000 in at least one condition (Figure 4C, D). Among these, GDF-15 and IL-8 showed higher signal intensity in the AMA condition than the CTL condition, and GDF-15 showed higher signal intensity in the Doxo condition than the CTL condition (Figure 4D). Signal intensities were lower in the Doxo condition than the control for 17 of these 18 cytokines; however, RNA yields from cells in each condition were found to be similar (CTL: 24.9 ng/μL, Doxo: 21.5 ng/μL, AMA: 20.8 ng/μL). These findings suggest that Doxo and AMA drive senescence-associated transcriptional signatures potentially without an accompanying, broad SASP in iNs.

### Weighted gene co-expression network analysis identifies transcriptomic programs associated with doxorubicin and antimycin A treatment in iNs

To identify coordinated gene expression programs and hub genes associated with Doxo-treated and AMA-treated iN cell states, we used weighted gene co-expression network analysis (WGCNA). WGCNA detects modules of co-expressed genes across samples, assesses their correlations with experimental conditions, and identifies highly connected hub genes within each module [42]. WGCNA detected 13 modules of correlated genes, 5 of which were significantly correlated with either of the treated conditions (Figure 5A; Supplementary Table 12-16). GO enrichment was subsequently performed on each of these 5 modules, each of which showed significantly enriched GO terms except for Linen (Figure 5B).

Two modules correlated with Doxo treatment: Chocolate, enriched in terms related to cell migration, apoptotic signaling, and response to ketones and oxidative stress, and Black, enriched in terms related to cytoplasmic translation, the electron transport chain (ETC), and ATP synthesis (Figure 5B; Supplementary Table 17, 18). Two different modules correlated with AMA treatment: Burlywood, enriched in terms relating to oxidative phosphorylation, the ETC, and ATP synthesis and Tomato, enriched in terms relating to extracellular matrix organization, wound healing, and response to oxygen levels (Figure 5B; Supplementary Table 19, 20). Burlywood was also anti-correlated with Doxo treatment (Figure 5A).

Burlywood and Black modules having opposite correlations with Doxo treatment while both being enriched in terms relating to cellular respiration was surprising (Figure 5A, B). To better understand this, we examined the genes from the Burlywood and Black modules contributing to the GO enrichment for cellular respiration specifically and found that they were distinct in their relation to nuclear versus mitochondrial signaling. The majority of Black module genes contributing to GO enrichment for cellular respiration corresponded to nuclear-encoded subunits of ETC complexes I, III, IV, and V (Supplementary Table 18). In contrast, 8 of the 9 genes from Burlywood contributing to the GO enrichment for cellular respiration corresponded to mitochondrially encoded subunits of ETC complexes I, III, and IV (Supplementary Table 19). Of these 9 genes, 5 were shown to be significantly (padj < 0.05) differentially expressed in AMA-treated iNs, too few to produce enrichment for respiration-related terms among the AMA DEGs. This reconciles the cellular-respiration GO enrichment in the AMA-correlated Burlywood module with the absence of cellular respiration-related GO enrichment identified among AMA-treated iN DEGs (Figure 1F; Supplementary Table 3, 6). These results suggest that both treatments resulted in transcriptional program changes to cellular respiration in iNs, with Doxo treatment upregulating nuclear-encoded ETC complex subunit genes while suppressing mitochondrially encoded ETC complex subunit genes, and AMA treatment selectively upregulating mitochondrially encoded ETC subunit genes.

To visualize the 20 most highly connected genes from each module, we generated network plots using topological overlap matrices (Figure 5C). Among the highly connected genes in the Chocolate module were direct p53 targets SPATA18 and DDB2, consistent with p53/p21 pathway activation in response to Doxo treatment, along with lysosomal enzymes GBA1, HEXB, and CTSZ, as well as ER-associated proteins ERP29, PIGT, LRPAP1, and PRDX4 (Figure 5C; Supplementary Table 12). In the Black module, 12 of the 20 most highly connected genes encoded ribosomal proteins and 4 corresponded to nuclear-encoded mitochondrial proteins (Figure 5C; Supplementary Table 13). Of the most highly connected genes in the Burlywood module, 10 were mitochondrially encoded, including 7 genes encoding ETC subunits, and these 10 genes, in addition to PKN1, formed a distinct cluster in the module’s gene network (Figure 5C; Supplementary Table 14). Finally, of the Tomato module’s highly connected genes, 10 encoded extracellular matrix components or ECM-associated proteins (Figure 5C; Supplementary Table 15).

In summary, WGCNA revealed distinct transcriptional programs and hub genes associated with each stress response state, along with differences in how each stressor altered the expression of ETC subunit-encoding genes.

## DISCUSSION

Neuronal senescence has recently emerged as a possible contributor to sporadic Alzheimer’s disease (AD) [16, 17]. Here, we sought to better understand the molecular processes that drive the accumulation of senescent-like neurons in the AD brain. Our study demonstrates that genotoxic stress and mitochondrial stress elicit distinct stress response states in human iNs. Genotoxic stress by Doxo treatment produced a p21-associated senescent-like phenotype, whereas mitochondrial stress by AMA treatment produced only select features of senescence. Additionally, we show that both stressors modeled transcriptomic signatures from AD iNs, and that this concordance was more pronounced in iNs subjected to mitochondrial stress. Through WGCNA, we identified transcriptomic programs and hub genes associated with each stress-response state.

Senescence is initiated and maintained by, at minimum, the p53/p21 and the p16/pRB pathways. Genotoxic stress activates the p53/p21 pathway and subsequent engagement of the p16/pRB pathway [10]. Other senescence-inducing stressors that do not directly damage the genome or the epigenome can directly activate the p16/pRB pathway [10]. Studies have reported increased levels of p16-expressing neurons in the prefrontal cortex of post-mortem human AD brains relative to controls [16, 43]. These observations led us to hypothesize that senescence induced by genotoxic stress or mitochondrial dysfunction could be contributing to the increased burden of p16-positive neurons observed in the AD brain.

In our study, Doxo treatment resulted in a p21-associated senescent-like phenotype in iNs with a decrease in p16. p21 activation following genotoxic stress aligns with the previously established role of the p53/p21 pathway as part of the DNA damage response [10]. Whether Doxo treatment fails to increase p16 expression in neurons beyond the 2-week mark remains to be seen. Two independent studies of mice exposed to whole-body irradiation have demonstrated delayed increases in p16 expression appearing months after irradiation in several tissues, including the brain [44, 45]. It is therefore still possible that increased levels of p16 in neurons in AD post-mortem brains emerge as a long-term consequence of genotoxic stress. The mechanism underlying decreased levels of p16 in Doxo-treated iNs is unclear. CDKN2A was not significantly differentially expressed according to our bulk RNA-seq analysis of Doxo-treated iNs (Supplementary Table 2), possibly pointing towards an effect of doxorubicin on post-transcriptional or post-translational regulation of p16.

AMA-treated iNs did not show increases in either p16 or p21. However, they did exhibit a marked decrease in Lamin B1, a well-established hallmark of senescence that has previously been shown to be strongly induced by either direct p53 activation or direct p16 expression [46]. Given the absence of p16 or p21 upregulation in our AMA-treated iNs, mitochondrial dysfunction appears to promote Lamin B1 loss independently from these canonical senescence regulators. Within the 2-week timeframe studied, neither Doxo nor AMA increased levels of p16 in iNs. It therefore remains unclear what drives the accumulation of p16-positive neurons in the AD brain.

Recent studies suggest that senescent-like neurons produce a SASP [16, 47], and neuroinflammation is a pathological feature of AD [48]. Our findings suggest a more restricted stress-associated secretory profile in neurons following genotoxic or mitochondrial stress. Doxo-treated iNs showed elevated levels of GDF-15 secretion only, while AMA-treated iNs showed increases in GDF-15 and IL-8 secretion. The absence of a broad secretory response in our treated iNs is consistent with previous studies highlighting that neuroinflammation in AD generally originates from glial cells, rather than neurons [49]. It is also possible that mitochondrial dysfunction and genotoxic stress, at least from AMA or Doxo treatment, do not drive broad SASP-related secretion in neurons.

Analyses of gene expression changes associated with Doxo- and AMA-induced stress response states revealed several transcriptomic programs with possible relevance to AD. We identified a signature characterized by increased expression of genes associated with oxidative phosphorylation and ATP synthesis that was shared between the Doxo-treated iNs and AD donor iNs. This signature was driven primarily by elevated expression of nuclear-encoded electron transport chain (ETC) subunit genes. DNA damage has been linked to increases in oxidative phosphorylation, likely because the DNA damage response is energetically intensive and depletes ATP, triggering upregulation of oxidative phosphorylation [50, 51].

In our system, the upregulation of genes associated with oxidative phosphorylation and ATP synthesis was observed 13 days after the initial 24-hour Doxo exposure, indicative of longer-term metabolic adaptation. This adaptation would be consistent with increases in mitochondrial copy number and mitochondrial respiration observed in Doxo-induced senescence in primary fibroblasts [52, 53]. Notably, Doxo-treated iNs also showed a decrease in expression of mitochondrially encoded ETC subunit genes, possibly due to mitochondrial DNA damage from Doxo treatment [54]. Interestingly, a previous study found a functional switch to glycolysis with no change in mitochondrial respiration between iNs from AD donors and iNs from healthy age-matched controls [55]. Therefore, while our study identified upregulation in genes associated with oxidative phosphorylation in both Doxo-treated iNs and AD iNs, in AD iNs, this signature may not correspond to a functional increase in mitochondrial respiration. Future studies should address why oxidative phosphorylation-related gene expression is increased in AD iNs despite no corresponding increase in mitochondrial function.

AMA treatment showed a stronger overlap in transcriptomic signatures with AD iNs relative to Doxo treatment. AMA-treated iNs and iNs from AD donors shared increased expression of genes corresponding to translational machinery and cytoplasmic translation. Because mitochondrial impairment typically produces energetic stress and reduced global protein synthesis [56, 57], the increase seen in AMA-treated iNs was unexpected. Translation is highly ATP intensive [58] and reduced mitochondrial ATP production drives AMPK activation and mTORC1 inhibition, reducing ribosome biogenesis and translation initiation [59, 60]. Mitochondrial stress also activates the integrated stress response (ISR) through eIF2α phosphorylation, resulting in global translation attenuation [56, 61]. Notably, the ISR is associated with increased secretion of GDF-15 [62–64], which was increased in the conditioned media from the AMA-treated iNs. In AD brains, evidence similarly suggests impaired global mRNA translation in neurons [65, 66]. Specifically, AD brain sections show high levels of phosphorylated eIF2α compared to sections from young individuals and age-matched controls [67], pointing to ISR activation and potential attenuation of translation. Future studies should determine whether the upregulation of genes involved in translational processes in response to mitochondrial dysfunction in our model represents a true increase in ribosome biogenesis and translational activity or a compensatory stress response to potential decreases in translation from mitochondrial stress.

AMA-treated iNs also showed increased expression of mitochondrially encoded ETC subunit genes, the opposite of the decreased expression of mitochondrially encoded ETC subunit genes in Doxo-treated iNs. We hypothesize this increase represents a compensatory response to complex III inhibition by AMA. Future studies should explore the mechanisms regulating ETC subunit expression in AD neurons.

Among the transcriptomic changes shared between the Doxo or AMA-treated iNs and AD iNs, downregulation of synapse-associated processes showed the strongest overlap. This is highly relevant to AD, as synapse loss is a feature of AD [68], and genes associated with synaptic function have been shown to be downregulated in neurons in the prefrontal cortex of AD patients [69]. This is also notable considering Doxo and AMA treatment produced largely distinct stress-response phenotypes overall and suggests a convergent endpoint despite distinct upstream insults. However, the strength of the overlap between downregulated genes from each condition and downregulated genes in AD iNs differed, with downregulated genes in the AMA-treated iNs showing stronger overlap with downregulated genes in AD iNs. This highlights mitochondrial stress as a possible driver of decreased synaptic gene expression in iNs from AD donors.

The mechanisms underlying the concordance between AMA and AD iN transcriptomic signatures remain unclear. AMA binds to complex III of the electron transport chain and inhibits the electron transfer from ubiquinol to cytochrome c, disrupting mitochondrial ATP synthesis [37]. Disruption of oxidative phosphorylation can force cells to compensate by shifting to glycolysis [70, 71]. AD iNs exhibit a Warburg-like glycolytic shift, albeit without impaired mitochondrial respiration [55]. Although concordance in gene expression signatures does not necessarily imply a shared underlying mechanism, it is plausible that the glycolytic shift occurring in both the AMA-treated iNs and AD iNs could contribute to the similarity of their transcriptomic signatures.

Several limitations should be considered when interpreting the results of this study. Our *in vitro* iN system may not fully recapitulate *in vivo* neuronal phenotypes. The cell culture model lacks glial cells, three-dimensional architecture, and vasculature, and therefore cannot capture cell-to-cell interactions and non-neuronal contributions important to brain aging and AD pathology. Additionally, because iNs are generated via direct differentiation from fibroblasts rather than through neurodevelopmental lineage progression, they may retain fibroblast-associated characteristics and do not fully recapitulate the developmental and aging trajectory of endogenous brain neurons. Doxo and AMA also induce cellular stress through discrete mechanisms of action which likely differ from decades-long accumulation of molecular damage in the human brain [7, 72].

Future work should elucidate the functional consequences associated with the stress-induced transcriptional changes described here. Furthermore, potential drivers of the cell states identified in this study should be investigated at the protein level in neurons. Further studies will also be required to define the molecular mechanisms underlying the accumulation of senescent-like neurons in the AD brain. Collectively, our findings underscore the importance of mitochondrial stress, and to a lesser extent genotoxic stress, as potential drivers of AD-associated changes in gene expression in neurons.

## CONCLUSION

We show that genotoxic stress and mitochondrial dysfunction in neurons are associated with distinct senescence signatures, with genotoxic stress inducing a p21-associated senescence signature and mitochondrial dysfunction producing solely Lamin B1 loss without p16/pRB or p53/p21 activation. Additionally, neither stressor induced a broad SASP. Transcriptomically, genotoxic stress and mitochondrial dysfunction induced gene expression signatures that overlapped strongly with those of AD iNs, with mitochondrial dysfunction showing the stronger overlap of the two. The functional consequences of these stress-induced transcriptomic changes and their role in sporadic AD neuronal pathology remain to be determined. This study also motivates further investigation into the effects of neuronal mitochondrial dysfunction as a targetable driver of sporadic AD pathology. This could inform the development of therapeutics targeting mitochondrial dysfunction or its downstream effectors to mitigate pathological neuronal states in sporadic AD.

## Supporting information

Supplementary Table 1 - Donor Info

Supplementary Table 2 - Doxo v. UT iNs DESeq2

Supplementary Table 3 - AMA v. UT iNs DESeq2

Supplementary Table 4 - GO Doxo DEGs Up

Supplementary Table 5 - GO Doxo DEGs Down

Supplementary Table 6 - GO AMA DEGs Up

Supplementary Table 7 - GO AMA DEGs Down

Supplementary Table 8 - GO RRHO Doxo AD CoUp

Supplementary Table 9 - GO RRHO Doxo AD CoDown

Supplementary Table 10 - GO RRHO AMA AD CoUp

Supplementary Table 11 - GO RRHO AMA AD CoDown

Supplementary Table 12 - Chocolate Module Genes

Supplementary Table 13 - Black Moldule Genes

Supplementary Table 14 - Burlywood Module Genes

Supplementary Table 15 - Tomato Module Genes

Supplementary Table 16 - Linen Module Genes

Supplementary Table 17 - GO Chocolate Module

Supplementary Table 18 - GO Black Module

Supplementary Table 19 - GO Burlywood Module

Supplementary Table 20 - GO Tomato Module

## Acknowledgements

We would like to acknowledge Dr. Judith Campisi and the legacy she built in the field of senescence. We would like to thank the Buck Institute for letting the lab continue until we finish publishing papers started by Judy. We would also like to acknowledge UCI for providing donor fibroblasts to the Buck and the Gage lab for guidance with the iN differentiation. Additionally, we thank the BerkeleyCAL organizers and Dr. Dale Bredesen for his generous gift to the Campisi laboratory. All schematics and diagrams were made using BioRender. ChatGPT (https://chatgpt.com/), Claude (<u>claude.ai</u>) and Perplexity AI (<u>perplexity.ai</u>) were used in the preparation of the manuscript to improve writing and citations.

## Author contribution

D.C. conducted experiments and analyses. F.S. and K.S. helped with all bioinformatics analyses related to bulk RNA-seq analysis. A.S. and R.B. assisted with cell culture, immunofluorescence, and imaging and analysis. I.S.B. provided support on the Operetta CLS HTS. T.A.U.H. provided source code for the WGCNA. S.K.M. and K.A.W. cultured stocks of donor fibroblasts from UCI at the Buck. H.D. and M.B.J. cultured and provided stocks of donor fibroblasts from UCI. J.R.H. provided starting materials to set up the iN platform at the Buck. F.H.G. oversaw the collaboration with the Salk. D.F. runs the bioinformatics core at the Buck where K.S. and F.S. performed analyses. L.M.E. provided support on all aspects of the projects including setting up receiving donor fibroblasts from UCI. D.C. wrote the manuscript with input from co-authors. J.B.H. and P.Y.D. oversaw and directly supervised all aspects of the project. All authors reviewed the manuscript.

## Funding

The UCI-ADRC is funded by National Institutes of Health (NIH)/National Institute on Aging (NIA) Grant P30 AG066519. This work was supported by P01AG066591 (P.Y.D., L.M.E.) and Training Grant - NIA T32 AG052374 (J.B.H.). This work was also partially supported by the NIA grant 4 RF1 AG056306-07 (F.H.G.) and the California Institute for Regenerative Medicine (CIRM) grant INFR6.2-15440 (F.H.G.).

## Data availability

Raw sequencing data (FASTQ files) and processed bulk RNA-seq data will be deposited in the Gene Expression Omnibus (GEO) upon acceptance of this manuscript. All other data used in this study were obtained from previously published, publicly accessible resources, with source identifiers specified in the manuscript.

## STATEMENTS AND DECLARATIONS

### Competing Interests

No competing interests to report.

---

**Supplemental Fig. 1.**
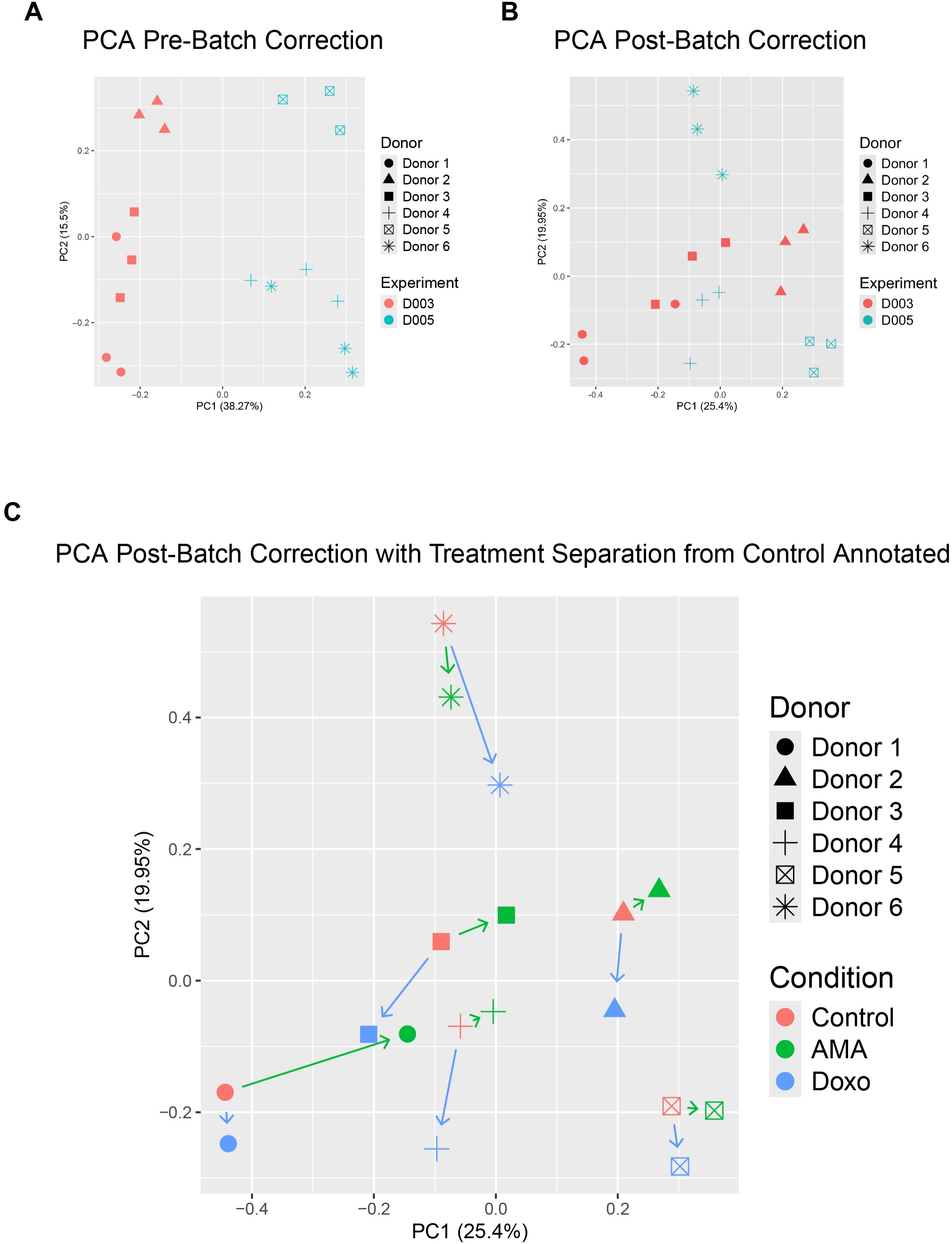
(A,B) Principal component analysis (PCA) performed using samples from each donor under each treatment condition colored by batch before (A) and after (B) batch correction. (C) Batch-corrected PCA plot including samples from each donor under each treatment condition as in (B), with arrows indicating directions of treatment-associated shifts

**Supplemental Fig. 2.**
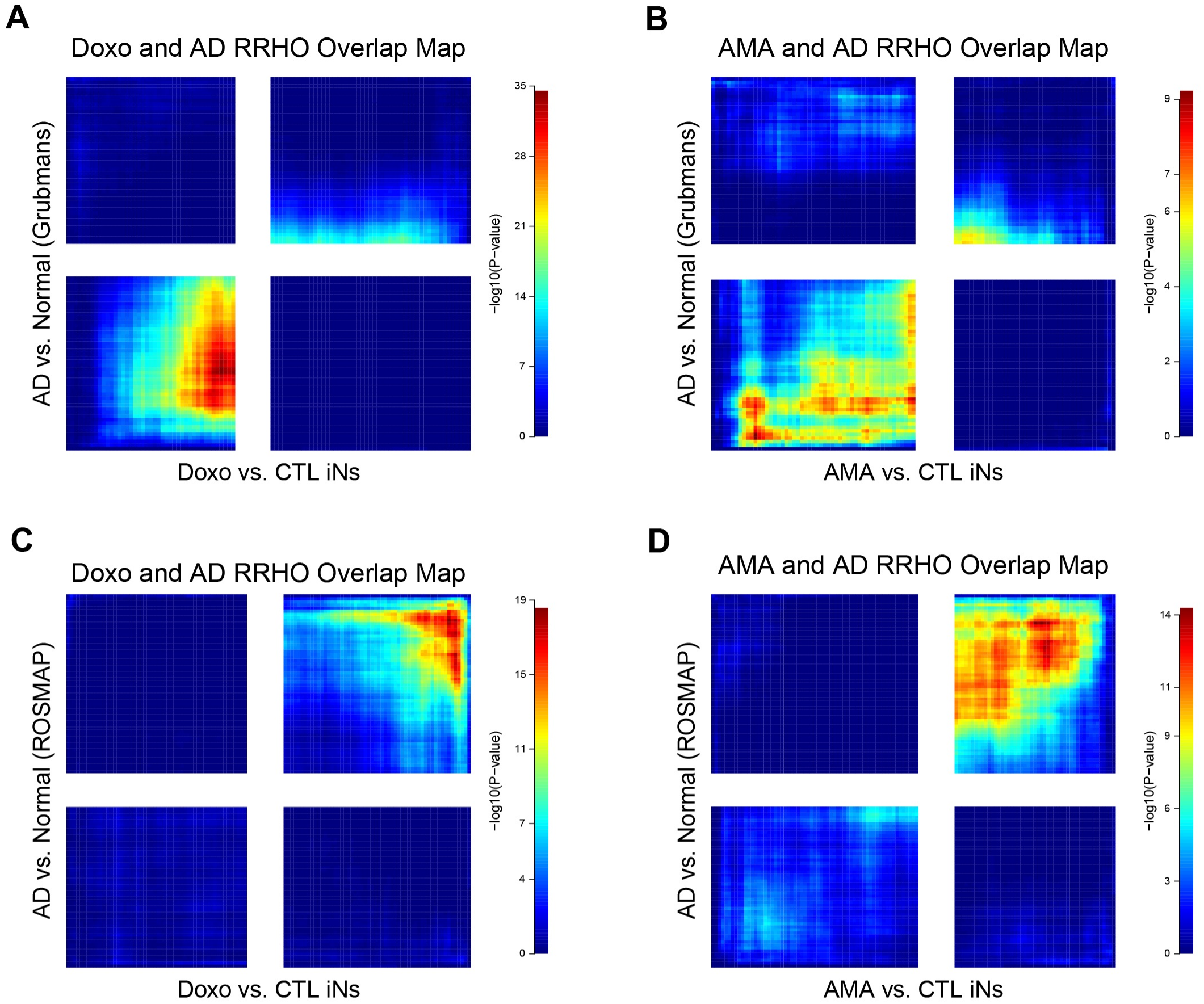
(A) RRHO map comparing Doxo-treated iNs versus UT iNs and AD neurons versus cognitively normal neurons from Grubman et al. [40]. (B) RRHO map comparing AMA-treated iNs versus UT iNs and AD neurons versus cognitively normal neurons from Grubman et al. [40]. (C) RRHO map comparing Doxo-treated iNs versus UT iNs and AD neurons versus cognitively normal neurons from Mathys et al. [41]. (D) RRHO map comparing AMA-treated iNs versus UT iNs and AD neurons versus cognitively normal neurons from Mathys et al. [41] snRNA-seq data from Grubman et al. [40] were pseudobulked for comparison with bulk RNA-seq data from Doxo- or AMA-treated iNs. snRNA-seq data from Mathys et al. [41] were downloaded from the AD Knowledge Portal (https://doi.org/10.7303/9618239), subsetted for excitatory neurons specifically, and also pseudobulked

**Supplemental Fig. 3.**
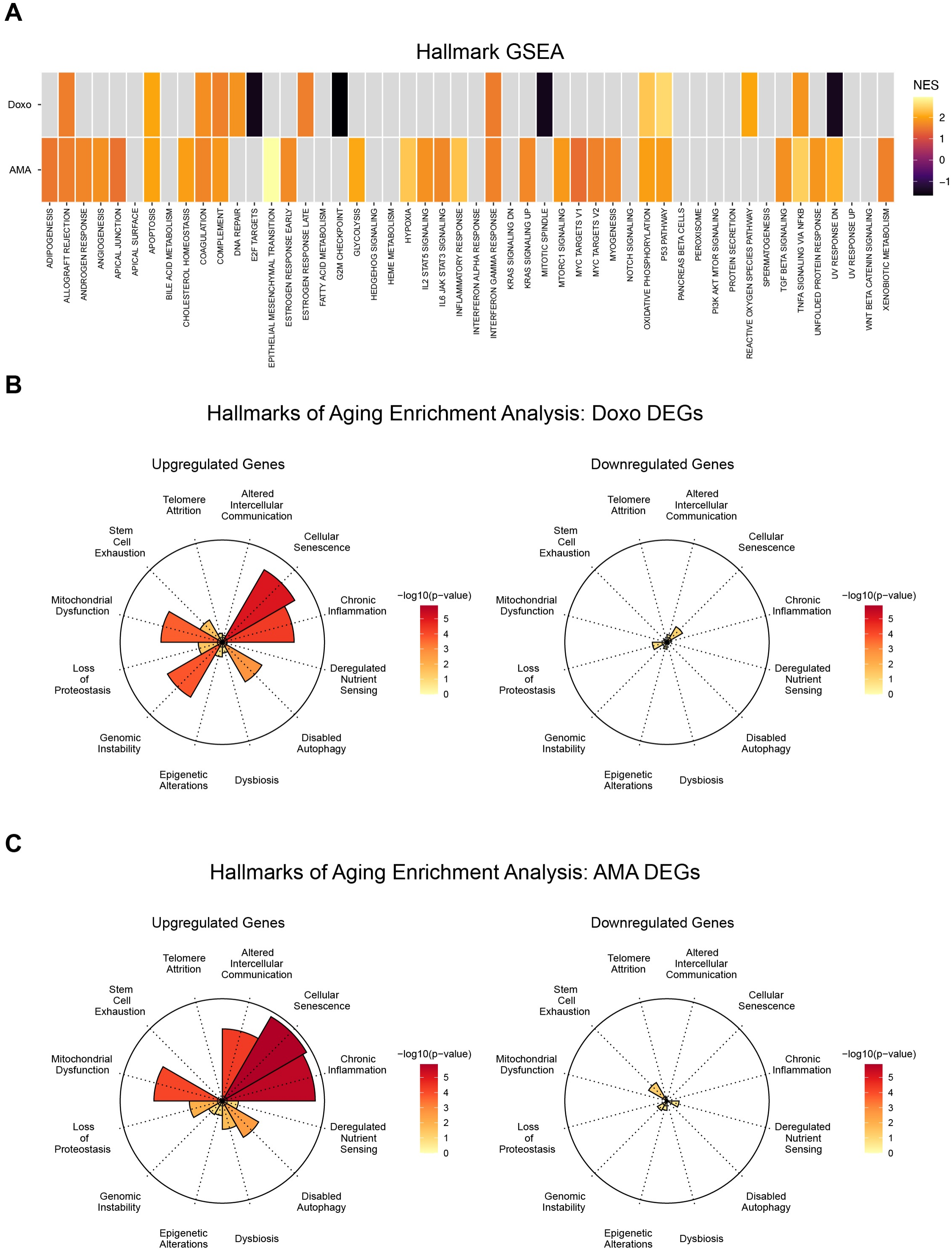
(A) Heatmap of results from gene set enrichment analysis (GSEA) performed using Hallmark gene sets for Doxo-treated iNs and AMA-treated iNs relative to UT iNs, with genes ranked according to the Wald statistic from differential expression analysis. Color represents normalized enrichment score. Grey indicates gene set was not significantly enriched (adjusted p-value > 0.05). (B) Hallmarks of aging enrichment analyses conducted using upregulated (log_2_ fold change > 0.5; left) and downregulated (log_2_ fold change < −0.5; right) DEGs (adjusted p-value < 0.01) from Doxo-treated iNs. (C) Hallmarks of aging enrichment analyses conducted using upregulated (log_2_ fold change > 0.5; left) and downregulated (log_2_ fold change < −0.5; right) DEGs (adjusted p-value < 0.01) from AMA-treated iNs

**Supplemental Fig. 4.**
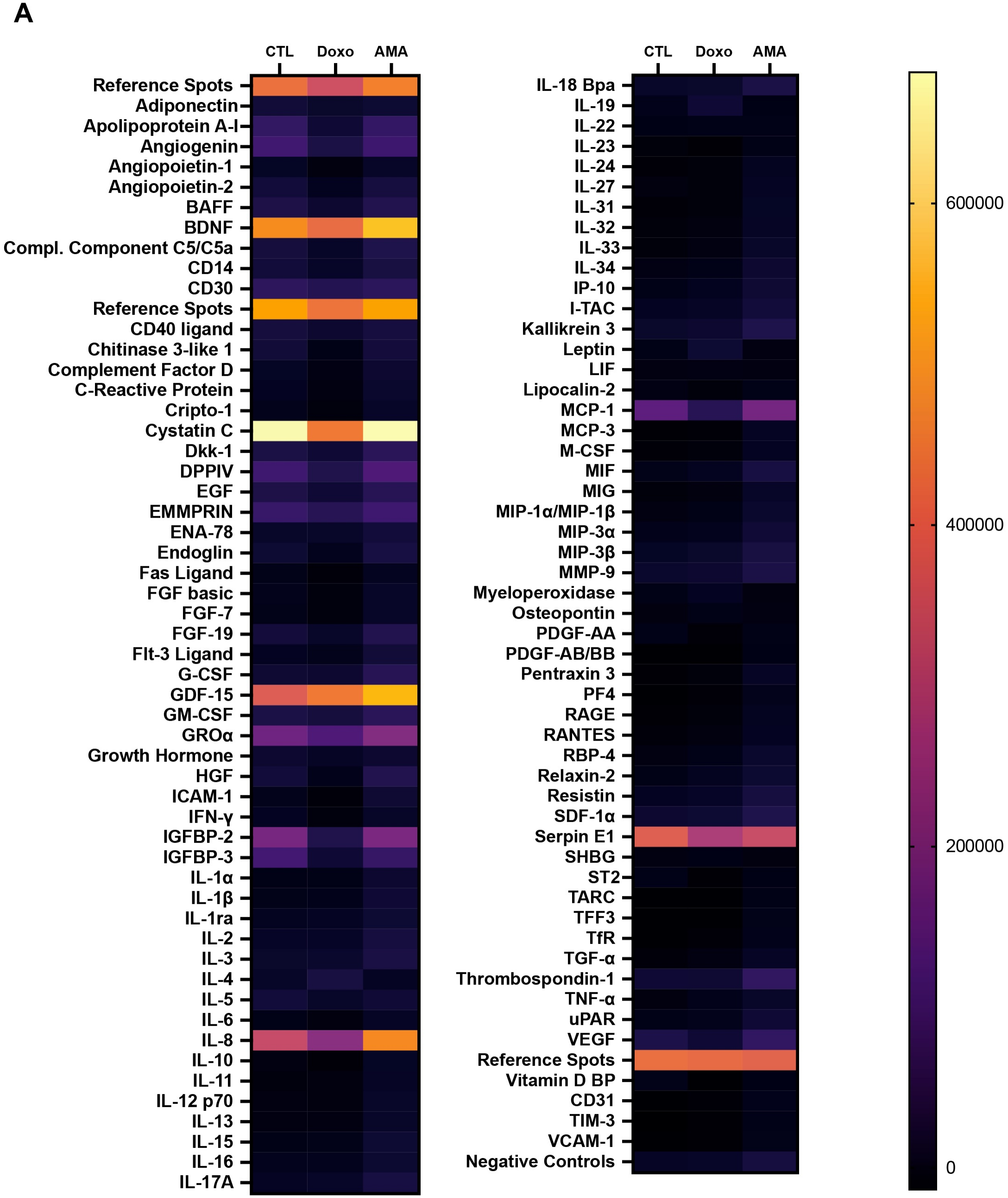
(A) Heatmap indicating pixel intensities from cytokine array analysis including all 105 cytokines quantified

## Supplementary Material Descriptions

Supplementary Table 1. Dermal fibroblast donor information

Supplementary Table 2. Differential expression analysis results for Doxo-treated iNs versus UT iNs

Supplementary Table 3. Differential expression analysis results for AMA-treated iNs versus UT iNs

Supplementary Table 4. GO enrichment results for DEGs upregulated in Doxo-treated iNs relative to UT iNs

Supplementary Table 5. GO enrichment results for DEGs downregulated in Doxo-treated iNs relative to UT iNs

Supplementary Table 6. GO enrichment results for DEGs upregulated in AMA-treated iNs relative to UT iNs

Supplementary Table 7. GO enrichment results for DEGs downregulated in AMA-treated iNs relative to UT iNs

Supplementary Table 8. GO enrichment results for genes co-upregulated in Doxo-treated iNs and AD iNs with the most significant overlaps as identified by RRHO.

Supplementary Table 9. GO enrichment results for genes co-upregulated in AMA-treated iNs and AD iNs with the most significant overlaps as identified by RRHO.

Supplementary Table 10. GO enrichment results for genes co-downregulated in Doxo-treated iNs and AD iNs with the most significant overlaps as identified by RRHO.

Supplementary Table 11. GO enrichment results for genes co-downregulated in AMA-treated iNs and AD iNs with the most significant overlaps as identified by RRHO.

Supplementary Table 12. WGCNA chocolate module genes with gene connectivity data Supplementary Table 13. WGCNA black module genes with gene connectivity data

Supplementary Table 14. WGCNA burlywood module genes with gene connectivity data Supplementary Table 15. WGCNA tomato module genes with gene connectivity data Supplementary Table 16. WGCNA linen module genes with gene connectivity data Supplementary Table 17. GO enrichment results for chocolate module genes Supplementary Table 18. GO enrichment results for black module genes Supplementary Table 19. GO enrichment results for burlywood module genes Supplementary Table 20. GO enrichment results for tomato module genes

## Notes

### Competing Interest Statement

The authors have declared no competing interest.

